# GCN2-Dependent Regulation of Endothelial-to-Mesenchymal Transition

**DOI:** 10.64898/2026.12.10.772803

**Authors:** Phoenix Toboz, Mehdi Amiri, Joseph R Dominguez, Sarath Babu Nukala, Negar Tabatabaei, Amir Rashidian, Preetish Kadur Lakshminarasimha Murthy, Bisheng Zhou, Nahum Sonenberg, Issam Ben-Sahra, Ki-Wook Kim, Sang Ging Ong, Soroush Tahmasebi

## Abstract

GCN2 (General control nonderepressible 2) is an amino acid sensor kinase that coordinates mRNA translation with amino acid availability through phosphorylation of the alpha subunit of translation initiation factor eIF2 (eIF2α). Amino acid deficiency can have both pro- and anti-angiogenic effects. Here, we used human induced pluripotent stem cell-derived endothelial cells (hiPSC-ECs) to demonstrate that GCN2 is required to maintain EC viability and to prevent their transition into a mesenchymal phenotype in response amino acid deprivation. In hiPSC-ECs lacking GCN2, l-asparaginase (ASNase) treatment (depleting both L-asparagine and L-glutamine) induces gene expression and a phenotypic change consistent with endothelial-to-mesenchymal transition (EndMT). ASNase triggers a GCN2-dependent transcriptional program important for angiogenesis, amino acid metabolism and glutathione homeostasis (e.g. *CHAC1*, *SLC7A11*). Lack of GCN2 induces mitochondrial stress and suppresses oxidative phosphorylation in response to amino acid deprivation. Inhibition of the cystine importer SLC7A11 or the mitochondrial glutathione importer SLC25A39 recapitulates the GCN2-null EndMT phenotype in WT hiPSC-ECs.

## Introduction

The integrated stress response (ISR) pathway is a cellular adaptation mechanism that allows cells to withstand stress conditions via translational and transcriptional reprogramming^1^. The ISR in vertebrates consists of four stress sensing kinases, known as the eukaryotic translation initiation factor 2-alpha kinases (eIF2AKs). These kinases which include Heme-Regulated Inhibitor (HRI); eIF2AK1, Protein Kinase double-stranded RNA-dependent (PKR); eIF2AK2, PKR-like Endoplasmic Reticulum Kinase (PERK); eIF2AK3 and General Control Nonderepressible 2 (GCN2); eIF2AK4, share the same target, the alpha subunit of eIF2 (eIF2α). GCN2 is the most conserved member of eIF2AKs that in response to amino acid deprivation phosphorylates eIF2α at serine 52. Phosphorylated eIF2α (p-eIF2α) forms an inhibitory complex with eIF2B (a guanine exchange factor (GEF) for eIF2), thereby preventing the recharging of eIF2-GDP with GTP. This leads to depletion of ternary complex (TC; consists of eIF2, GTP, Met-tRNA_i_^MET^), subsequently halting protein synthesis. Low TC levels however promote the translation of a specific subset of mRNAs harboring inhibitory uORFs, such as Activating Transcription Factor 4 (ATF4).

Amino acids, in addition to their canonical role in protein synthesis, play a cell type-specific role in endothelial cells (ECs) by regulating metabolism and altering signaling pathways. Several lines of evidence suggest that calorie or amino acid restriction promotes angiogenesis and vascular health^2,3^. For example, restriction of sulfur amino acids (methionine and cysteine) has a pro-angiogenic effect^3^. This effect, however, does not apply uniformly to all amino acids. Specifically, glutamine withdrawal blocks vessel sprouting, EC proliferation and migration^4^.

Endothelial-to-mesenchymal transition (EndMT) is a change in EC state parallel to epithelial-to-mesenchymal transition (EMT), in which ECs acquire mesenchymal lineage properties^5^. EndMT is the underlying mechanism for several physiological (e.g. heart valve development^6^) and pathological (e.g. pulmonary hypertension^7^, atherosclerosis^8^) conditions. Transforming growth factor β (TGF-β) is the best-understood trigger of EndMT^9^. In addition to TGF-β, several external (mechanical force, high glucose), and internal (ROS) cues can trigger or synergistically enhance EndMT. However, the effects of amino acid deprivation on EndMT and the role of the GCN2-eIF2α pathway in this process remain unknown. In this study, using human induced pluripotent stem cell (hiPSC)-derived ECs, we find that the GCN2-eIF2α pathway plays a critical role in protecting EC identity and inhibiting EndMT during amino acid deficiency. Furthermore, this protective effect is mediated by a subset of GCN2 targets involved in cystine import, cysteine metabolism and mitochondrial glutathione import.

## Results

### GCN2 promotes human iPSC-ECs survival and function during asparagine and glutamine deprivation

GCN2 (encoded by EIF2AK4) is one of four core kinases in the integrated stress response (ISR) pathway and is ubiquitously expressed across diverse human endothelial cell (EC) populations (Figure S1A)^10^. To assess the function of GCN2 in human ECs, we employed CRISPR-Cas9 technology to generate GCN2 knockout (KO) human iPSC lines. GCN2 KO clone 10 has one allele with an 11-base pair (bp) deletion and 1 allele with a 1 bp insertion and GCN2 KO clone 16 is homozygous for a 1 base pair insertion (Figure S1B). We validated the expression of pluripotency markers Octomer-binding transcription factor 4 (OCT4) and Stage-specific embryonic antigen-4 (SSEA4) in the WT and GCN2 KO hiPSCs using immunofluorescence staining (Figure S1C). Loss of GCN2 protein expression in both GCN2 KO cell lines was verified by western blotting (Figure S1D).

Using a well-established monolayer differentiation protocol^11^, WT and GCN2 KO hiPSC cell lines were differentiated into ECs and CD144 (VE-Cadherin) microbeads were used to purify fully differentiated ECs (hiPSC-ECs) (Figure 1A). Time course analysis revealed that the phosphorylation of eIF2α was higher in WT cells compared to GCN2 KO cells on day 1 and further increased on day 3 of differentiation (Figure 1B). Additionally, we observed a delayed onset of VE-cadherin expression during GCN2 KO cell differentiation (Figure 1B). CD144-purified WT and GCN2 KO hiPSC-ECs displayed typical cobblestone morphology and expressed EC-specific marker VE-cadherin (Figure 1C). Western blot analysis confirmed loss of GCN2 expression in GCN2 KO hiPSC-ECs and a higher level of p-eIF2α in WT cells at steady state (Figure 1D). While some studies report a compensatory increase in PERK activity when GCN2 is inhibited^12,13^, tunicamycin (TM) treatment led to an increase in p-eIF2α in both WT and GCN2 KO hiPSC-ECs. This indicates that GCN2 abrogation did not result in compensatory PERK activation (Figure 1D).

**Figure 1.**
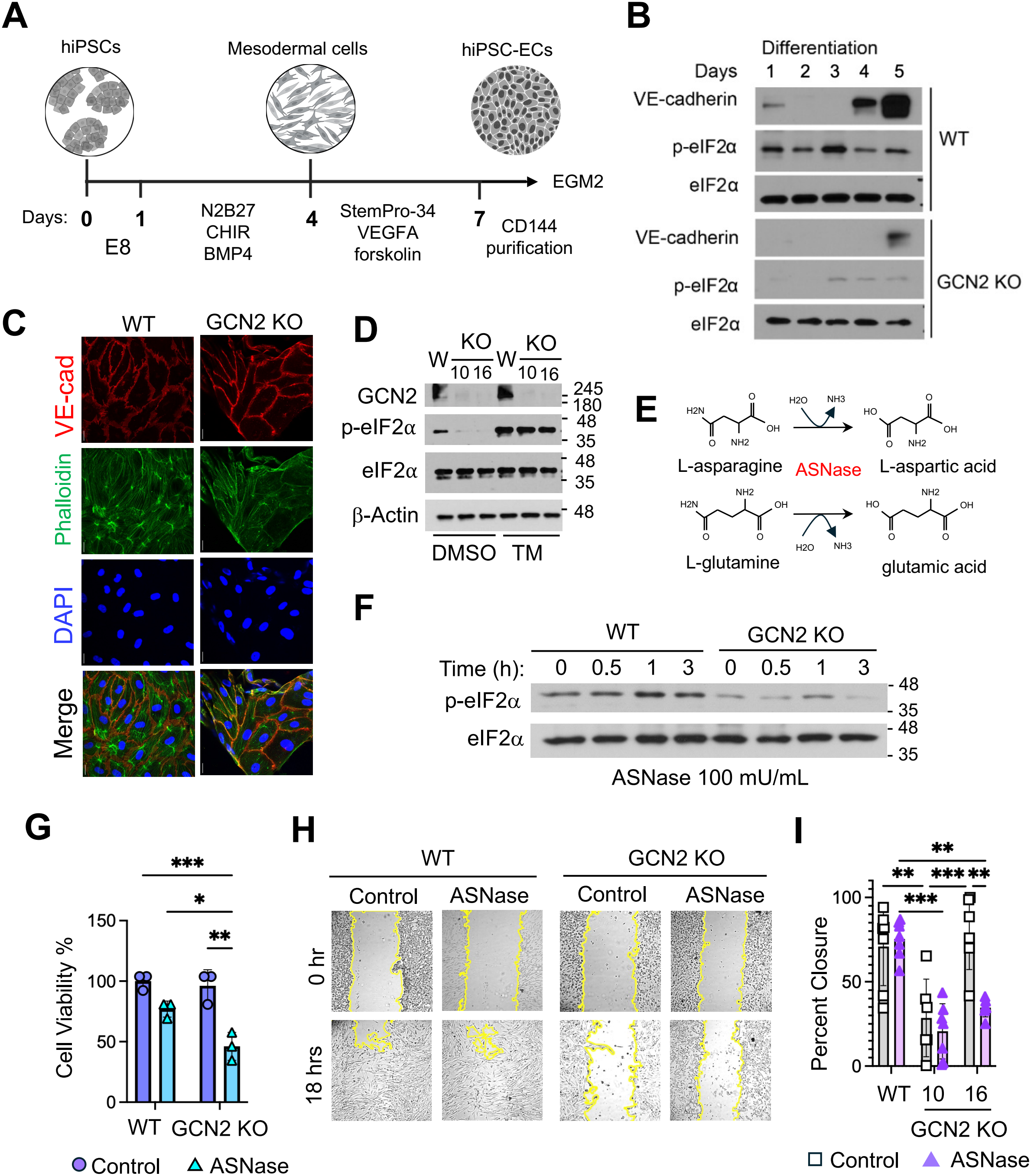
GCN2 promotes human ECs survival and function under amino acid deprivation. **A**. hiPSCs to ECs differentiation workflow. Created with BioRender.com. **B**. Western blot analysis of WT and GCN2 KO hiPSCs during differentiation to hiPSC-ECs. **C**. Immunofluorescence staining of VE-cadherin and Phalloidin in WT and GCN2 KO hiPSC-ECs on Day 10 following differentiation. Scale bar: 20 µm. **D**. Western blot analysis of WT (W) and GCN2 KO (KO) hiPSC-ECs ± tunicamycin (TM, 2 µg/ml for 3 hrs). **E**. L-asparaginase (ASNase) through depletion of L-asparagine and L-glutamine activates GCN2. **F**. The effect of ASNase treatment on p-eIF2α in WT and GCN2 KO hiPSC-ECs. **G**. WT and GCN2 KO hiPSC-EC viability after treatment with 1000 mU/mL ASNase for 48 hrs. Data shown are mean ± SD, significance determined by 2way ANOVA with Tukey multiple comparisons, *:P<0.05; **: P<0.01. **H**. Representative images of migration assay in WT and GCN2 KO hiPSC-ECs ± ASNase. **I**. Quantification of migration assay as percentage of the wound area closure (n=6-7). Data shown are mean ± SD, two-way ANOVA with Sidak’s multiple comparisons test, **: p<0.01; ***: p<0.001.

L-asparaginase (ASNase) is an enzyme that reduces asparagine by hydrolyzing L-asparagine into L-aspartic acid and ammonia, thereby activating GCN2 (Figure 1E). ASNase, in addition to asparaginase activity, has well-established glutaminase activity^14^ (Figure 1E). To determine the optimal ASNase concentration for activating the GCN2-eIF2α pathway, we first performed a dose-response titration on WT and GCN2 KO HEK293T cells (Figure S2A). Based on the observed p-eIF2α levels, we selected two specific concentrations of ASNase for all subsequent hiPSC-EC experiments to activate the GCN2-eIF2α pathway: 100 mU/mL (the minimum dose increasing p-eIF2α) for chronic treatment and 1000 mU/mL (a high-toxicity dose) for short-term treatment (Figures 1F and S2B). Next, we compared WT and GCN2 KO hiPSC-EC viability in response to ASNase treatment. After 24 hours, there was no significant decrease in viability in either WT or GCN2 KO hiPSC-ECs treated with 1000 mU/mL (Figure S2C). However, 48 hours following treatment, ASNase had a more significant toxic effect on GCN2 KO hiPSC-ECs compared to WT ASNase-treated hiPSC-ECs (Figures 1G and S2D). To test the impact of ASNase on hiPSC-EC migration, we measured the cells’ ability to migrate across a scratch in the monolayer. Cell migration was quantified by calculating the percentage of scratch closure after 18 hours (Figure 1H). ASNase had no effect on WT hiPSC-EC migration, while cell migration was impaired in both GCN2 KO hiPSC-EC 10 and 16 clones in response to ASNase (100 mU/mL) (Figure 1H and 1I). Notably, Clone 10 displayed a defect in cell migration even in the absence of ASNase (Figure 1I). Overall, our data demonstrate that GCN2 is required for the maintenance of endothelial p-eIF2α at the steady state and GCN2-eIF2α pawthay protects EC viability and migration during amino acid deprivation.

### Lack of GCN2 promotes EndMT in response to asparagine and glutamine deprivation

Under various stress conditions such as inflammation, hypoxia, or altered shear stress, ECs undergo EndMT^15^. During this process, ECs lose their characteristic tight junction proteins (e.g., VE-cadherin) and cobblestone morphology, and adopt an elongated, spindle-shaped, fibroblast-like, and tube-like appearance. Notably, GCN2 KO hiPSC-ECs exhibited distinct morphological alterations upon ASNase treatment extending beyond 24 hours. The cells transitioned from a densely packed, cobblestone-like endothelial phenotype to a dissociated, spindle-shaped mesenchymal-like morphology with a loss of intercellular adhesion (Figure 2A). Immunostaining of GCN2 KO hiPSC-ECs treated with ASNase (100 mU/mL) for 48 hours, showed loss of cell-to-cell contact, stress fiber formation and VE-cadherin internalization with some cells displaying complete suppression of VE-cadherin expression (Figure 2B).

**Figure 2.**
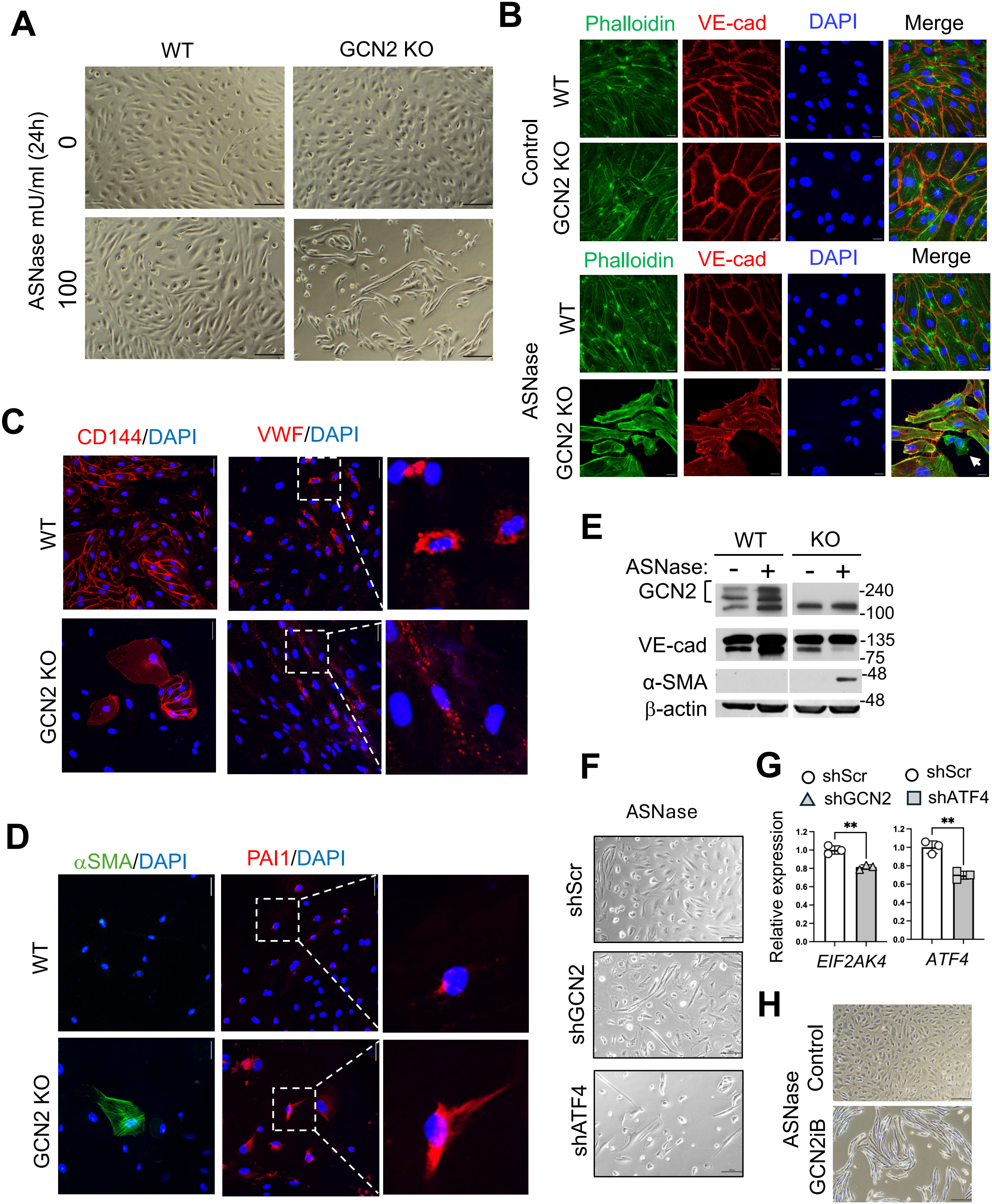
GCN2 protects against EndMT during amino acid deprivation. **A**. Brightfield images of hiPSC-ECs treated with ASNase for 24 hrs. Scale bar: 100 µm. **B**. Confocal microscopy images of WT and GCN2 KO hiPSC-EC in presence or absence of ASNase (100 mU/mL) for 48 hrs. White arrowhead indicates an hiPSC-EC with suppressed VE-cad expression. Immunostaining of (**C**) EC markers: CD144 (VE-cadherin), and VWF and, (**D**) mesenchymal markers: α−SMA, and PAI-1 following 5 days of ASNase treatment (100 mU/mL). Scale bar: 50 µm. **E**. WB analysis of WT and GCN2 KO (KO) hiPSC-EC in presence or absence of ASNase treatment (100 mU/mL) for 7 days. **F**. Brightfield images of ASNase (100 mU/mL for 48 hrs)-treated WT hiPSC-ECs transfected with non-targeting shRNA (shScr), or shRNA against GCN2 or ATF4. **G**. RT-qPCR analysis of the cells described in F. **H**. Brightfield images of control or GCN2iB (1 µM) treated WT hiPSC-ECs co-treated with ASNase (100 mU/mL) for 5 days.

These initial observations suggested that the lack of asparagine and glutamine in GCN2 KO hiPSC-ECs might induce EndMT. To evaluate whether the absence of GCN2 induces mesenchymal-specific markers in response to chronic ASNase exposure, we treated WT and GCN2 KO hiPSC-ECs with ASNase (100 mU/mL) for five days. Immunostaining revealed a marked reduction in endothelial markers, VE-cadherin (CD144) and von Willebrand factor (VWF) (Figures 2C), along with an increase of mesenchymal markers, alpha-smooth muscle actin (α−SMA) and plasminogen activator inhibitor-1 (PAI-1) in GCN2 KO hiPSC-ECs compared to their WT counterparts (Figures 2D and S2E). Western blot analysis confirmed that ASNase treatment depleted VE-cadherin and induced α−SMA protein expression specifically in GCN2 KO hiPSC-ECs, an effect not observed in WT (Figures 2E). To confirm that the observed EndMT phenotype was due to GCN2 deficiency rather than off-target CRISPR-Cas9 effects, we employed independent validation via short hairpin RNA (shRNA) knockdown of GCN2 and ATF4 and a pharmacological approach using a GCN2 inhibitor (GCN2iB)^16^. The shRNA-mediated suppression of GCN2 and ATF4 expression led to mesenchymal-like morphological changes following 48 hours of ASNase treatment (100 mU/mL) (Figure 2F and 2G). Consistently, after 5 days of co-treatment with GCN2iB (1 μM) and ASNase (100 mU/mL), WT hiPSC-ECs showed morphological changes identical to those observed in ASNase-treated GCN2 KO hiPSC-ECs (Figure 2H). Specifically, the cells became elongated and spindle-shaped, which was accompanied by a significant loss of cell-to-cell adhesion (Figure 2H). Together, these data demonstrate that the GCN2-eIF2α-ATF4 pathway hinders EndMT under asparagine and glutamine deficiency.

### GCN2-sensitive transcriptional network in hiPSC-ECs

To identify the immediate target genes mediating the inhibitory effect of GCN2-eIF2α-ATF4 on EndMT, we analyzed gene expression in WT and both GCN2 KO iPSC-EC lines in response to increasing ASNase concentrations (0, 100 and 1000 mU/mL) for 4 hours (Figure 3A). We considered a gene “GCN2-senstive” if the gene is upregulated in response to either 100 or 1000 mU/mL ASNase only in WT hiPSC-ECs. This short-term treatment identified 76 protein coding genes whose induction in response to ASNase was dependent on GCN2. Semantic similarity of significant GO:BP terms analysis identified 16 GCN2-sensitive biological clusters (Figures 3B and S3). Among the identified GCN2-sensitive targets were genes involved in amino acid transport (*SLC7A* family, *SLC38A1*), amino acid synthesis and metabolism (*ASNS, CTH, PHGDH*, and *PSAT1*) and GSH metabolism (*SLC7A11, CTH*) (Figure 3C). We also identified a subset of genes that are involved in vascular/endothelial biology and function (*ADM2, HTR7, PER2,* and *VEGFA*), with some playing a critical role in regulating EndMT (*ADM2, PER2, VEGFA*)^17,18^(Figure 3C). Using RT-qPCR, we validated several of these differently expressed gene targets (Figure 3D).

**Figure 3.**
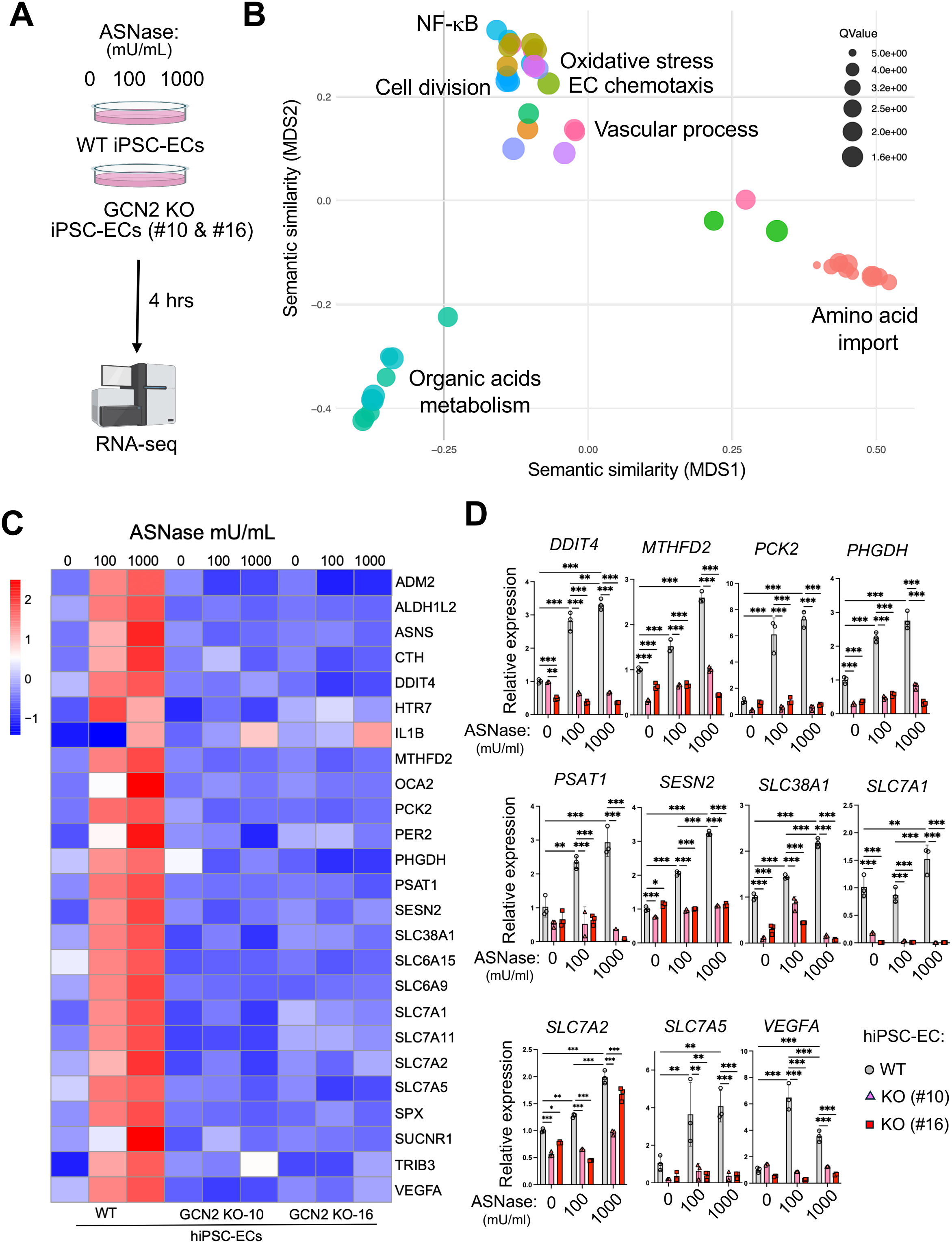
GCN2-sensitive biological processes in hiPSC-ECs. **A**. A summary of the experimental procedure. WT and GCN2 KO hiPSC-ECs were treated with 0, 100, or 1000 mU/mL ASNase for 4 hours. Created with BioRender.com. **B**. Semantic similarity of significant GO:BP (Gene Ontology: Biological Process) terms identified in GCN2-sensitive genes in hiPSC-ECs. **C**. A heat-map displays a subset of mRNAs that show sensitivity to GCN2 activity in hiPSC-ECs and belong to amino acid import, organic acid metabolism and vascular process GO:BP terms. **D**. RT-qPCR analysis of a subset of GCN2-senstive genes described in A. Data shown are mean ± SD, n=3. Significance determined by two-way ANOVA with Tukey’s multiple comparisons test, *: P<0.05; **: P<0.01; ***: P<0.001.

### Lack of GCN2 promotes EndMT via a TGFβ signaling-dependent and independent mechanism

Transforming growth factor-beta (TGFβ) is recognized as the best-studied and most potent inducer of EndMT^9^. Transforming growth factor beta-1 (TGF-β1) and interleukin-1 beta (IL-1β) synergistically drive EndMT via activating TGFβ signaling^19^. We treated WT and GCN2 KO hiPSC-ECs with TGF-β1 (10 ng ml^−1^) and IL-1β (1 ng ml^−1^) to compare with ASNase-induced EndMT. Unlike ASNase treatment which only induced EndMT in GCN2 KO cells, TGF-β1/IL-1β triggered typical EndMT morphological changes in both WT and GCN2 KO hiPSC-ECs (Figure 4A). Western blot analysis revealed that both ASNase and TGF-β1/IL-1β treatments suppressed VE-cadherin expression more rapidly in GCN2 KO hiPSC-ECs than in WT cells (Figure 4B). However, ASNase induced α-SMA expression more efficiently than TGF-β1/IL-1β in the GCN2 KO cells (Figure 4B). Additionally, RT-qPCR showed that, whereas ASNase preferentially induces EndMT markers in GCN2-deficient cells, the induction of EndMT following TGF-β1/IL-1β treatment exhibits less GCN2 dependency (Figure 4C). Consistent with immunostaining and western blot results, expression of mesenchymal markers ACTA2 (encoding α-SMA), SNAI1 (encoding Snail1) and SERPINE1 (encoding PAI-1) were preferentially induced in ASNase-treated GCN2 KO hiPSC-ECs, an effect that was not observed in response to TGF-β1/IL-1β treatment (Figure 4C). In addition, ASNase treatment suppressed the expression of EC-specific markers CD144 (VE-cadherin) and PDGFB in GCN2 KO cells more efficiently than WT cells, whereas there was no significant difference in the expression of these factors between TGF-β1/IL-1β-treated WT and GCN2 KO hiPSC-ECs (Figure 4C). EC markers CD31 and VWF were preferentially suppressed in GCN2 KO cells in both ASNase and TGF-β1/IL-1β treatment conditions. Together these data suggest that GCN2-eIF2α pathway regulation of EndMT is both dependent and independent of TGFβ signaling.

**Figure 4:**
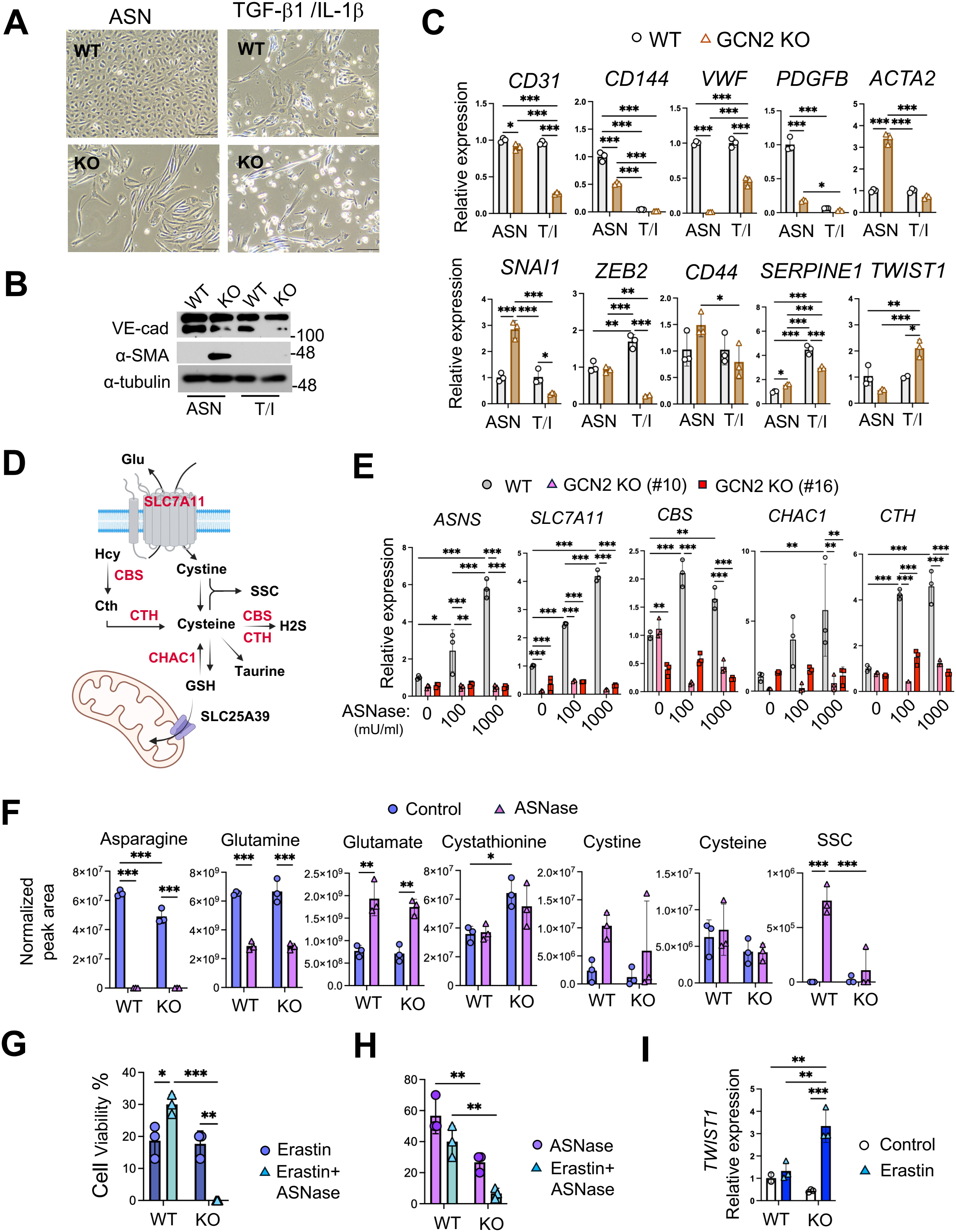
Amino acid deprivation induces EndMT in GCN2-deficient endothelial cells through a TGFβ-dependent and independent mechanism. **A**. Brightfield images of WT and GCN2 KO (KO) hiPSC-ECs treated with ASNase (ASN, 100 mU/mL) or TGF-β1 (10 ng ml^−1^) + IL-1β (1 ng ml^−1^) (T/I) for 5 days. Scale bar: 100 µm. **B**. Western blot analysis of VE-cadherin and alpha-SMA of hiPSC-ECs treated with ASNase or T/I for 5 days. **C**. RT-qPCR analysis of EndMT markers in cells described in D. Data shown are mean ± SD, n = 3, Two-way ANOVA with Tukey’s multiple comparisons test, *: P<0.05; **: P<0.01; ***: P<0.001. **D**. Schematic summary of key GCN2-sensitive genes (in red) involved in cysteine and glutathione metabolism identified in our RNA-seq analysis of WT and GCN2 KO hiPSC-ECs. Created with BioRender.com. **E**. RT-qPCR analysis of a subset of GCN2-senstive genes described in A. Data shown are mean ± SD, n = 3. **F**. Quantification of metabolites in hiPSC-ECs in presence and absence of ASNase. Data are shown as mean ± SD, n = 3. **G-H**. Cell viability % of hiPSC-ECs treated with Erastin (5 µM), ASNase (1000 mU/mL) (**G**) or Erastin and ASNase (**H**) for 48 hrs. Data are shown as mean ± SD, n = 3. **I**. RT-qPCR analysis of cells in presence or absence of Erastin (5 µM, 48 hrs), n = 3. Two-way ANOVA with Tukey’s multiple comparisons test, *: p<0.05; **: p<0.01; ***: p<0.001. ASNS, asparagine synthetase; CBS, cystathionine b-synthase; CHAC1, ChaC glutathione-specific gamma-glutamylcycotransferase 1; CTH, cystathionine gamma-lyase; Glu, glutamate; GSH, glutathione; H2S, hydrogen sulfide; Hyc, homocysteine; SSC, s-sulfocysteine/cysteine-s-sulfate.

### In response to amino acid deficiency, GCN2 upregulates the expression of genes involved in cysteine and glutathione metabolism to prevent EndMT

RNA-seq analysis showed that the cystine-glutamate antiporter *SLC7A11* (xCT) and *CTH* were significantly upregulated in response to ASNase treatment in WT ECs and this induction was abrogated in the absence of GCN2 (Figure 3C). RT-qPCR analysis confirmed that the expression of several genes associated with cysteine and GSH metabolism is GCN2-dependent in hiPSC-ECs including *SLC7A11*, *CBS*, *CHAC1*, and *CTH* (Figure 4D and 4E). Many of these genes are recognized as direct ATF4 targets, which were confirmed by our ATF4 ChIP-seq analysis and others in various cell types^20,21^. Cystine import via SLC7A11 has been recently identified as a critical regulator of vascular development and repair^22^. We hypothesized that the deregulation of cysteine metabolism in GCN2 KO hiPSC-ECs may contribute to EndMT in response to amino acid deprivation. To test this hypothesis, we first conducted a metabolomics analysis of WT and GCN2 KO hiPSC-ECs in the presence or absence of ASNase (Figure 4F, S4A and S4B). As expected, metabolic profiling indicated that ASNase treatment significantly reduced the levels of asparagine (Figure 4F). Consistent with glutaminase activity, the level of glutamine was also significantly reduced in response to ASNase treatment (Figure 4F). In response to depletion of asparagine, cells upregulate expression of asparagine synthetase (ASNS) (Figure 4E), which catalyzes the conversion of aspartate and glutamine into asparagine and glutamate. ECs rely on ASNS activity for proliferation and vessel formation^4^. Since the expression of ASNS relies on GCN2 (Figure 4E), and asparagine synthesis requires glutamine, these factors account for the increased susceptibility of GCN2 KO ECs to ASNase. While we did not observe a significant difference in intracellular cystine and cysteine levels, the production of s-sulfo-cysteine (SSC), a catabolic product of cysteine, was significantly increased in WT cells in response to ASNase treatment compared to their GCN2 KO counterparts (Figure 4F). We utilized erastin, a small-molecule inhibitor of SLC7A11, to determine its effect on the viability of WT and GCN2 KO hiPSC-ECs. Unlike ASNase, treatment with erastin (5 μM) for 48 hours resulted in no significant difference in viability between WT and GCN2 KO hiPSC-ECs (Figure 4G). However, when erastin was combined with ASNase (1000 mU/mL), GCN2 KO hiPSC-ECs underwent complete cell death (Figure 4G and 4H). Interestingly, after 48 hours of erastin treatment, we observed a significant increase in *TWIST1,* a key marker of EndMT, in GCN2 KO hiPSC-ECs (Figure 4I). These data indicate that GCN2 activity is essential for cell viability and maintaining EC identity during amino acid deprivation via regulating cystine importer SLC7A11.

### GCN2 controls EndMT via regulation of mitochondrial glutathione importer SLC25A39 in hiPSC-ECs

One of the hallmarks of EndMT is mitochondrial oxidative stress, spatial reorganization and morphological remodeling ^23^. We used CellROX (Invitrogen), a fluorescent dye that detects ROS in live cells and MitoSOX (Invitrogen), a fluorescent dye that detects mitochondrial superoxide to assess oxidative stress in WT and GCN2 KO hiPSC-ECs in response to ASNase treatment. Using both dyes, we observed the formation of highly oxidative, round spots inside the GCN2 KO hiPSC-ECs undergoing EndMT (Figures S5A and 5A). In response to ASNase treatment mitochondria in GCN2 KO hiPSC-ECs undergo transition from a homogenous distribution to a polarized concentration (Figure S5B). Consistent with mitochondrial spatial reorganization and morphological remodeling, flow cytometry analysis MitoSOX-stained cells revealed increased granularity (increase in SSC) in ASNase-treated GCN2 KO hiPSC-ECs and increased mitochondrial ROS in GCN2 KO cells (Figure 5B). ECs have relatively few mitochondria compared to other cell types (e.g. hepatocytes) and rely heavily on anaerobic glycolysis rather than oxidative phosphorylation^24^. At steady state, ECs produce more than 85% of their ATP via anaerobic glycolysis^25^. Proliferation and pathological conditions such as pulmonary hypertension further increase their glycolytic flux. To assess whether lack of GCN2 impacts mitochondrial respiration during amino acid deprivation, we performed a mitochondrial stress test to track changes in oxidative phosphorylation, as judged by the oxygen consumption rate (OCR). We observed a uniform downward shift in OCR curves across all phases in response to ASNase treatment with a more significant effect on GCN2 KO cells (Figure 5C and S5C). These data indicate that ASNase treatment significantly suppressed oxidative phosphorylation in GCN2 KO hiPSC-ECs compared to their WT counterparts. Paradoxically, the expression of the genes encoding mitochondrial respiratory chain complexes were upregulated in ASNase-treated GCN2 KO hiPSC-ECs suggesting a compensatory increase to cope with metabolic stress (Fig 5D and S6A). Concomitantly, the expression of the genes involved in vascular development was suppressed in GCN2 KO cells, indicating that ASNase treatment triggered exit from EC state in these cells (Fig S6B and S6C).

**Figure 5.**
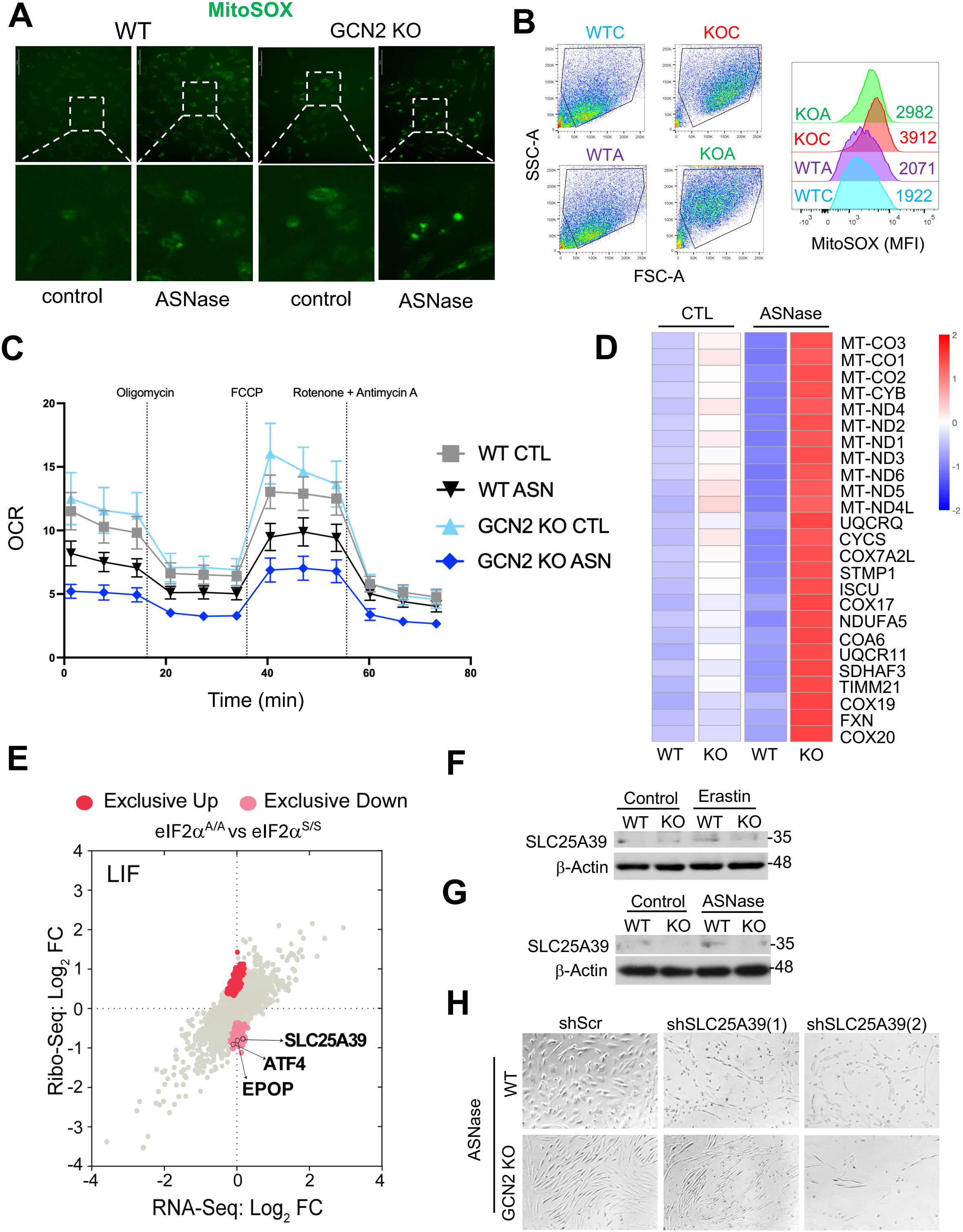
GCN2-eIF2α-SLC25A39 pathway mitigates EndMT through the inhibition of mitochondrial oxidative stress. **A.** MitoSOX green, fluorescent images of WT and GCN2 KO hiPSC-ECs ± ASNase 100 mU/mL for 48 hrs. **B**. Representative flow cytometry density plot and quantification of mitochondrial ROS. **C.** Mitochondrial respiration profile showing oxygen consumption rate (OCR) (pmol/min/total protein) in WT and GCN2 KO hiPSC-ECs ± ASNase 100 mU/mL for 24 hrs prior to assay. Data shown are mean ± SEM, n=4-8 samples. **D.** Heatmap showing the top 25 differentially expressed genes (DEGs) in GCN2 KO vs. WT hiPSC-ECs ± ASNase 100 mU/mL for 24 hrs. **E.** Scatter plot showing SLC25A39 like ATF4 among translationally downregulated genes in KI mESCs compared to WT mESCs cultured in serum-free condition + LIF. (adopted from^29^). **F**. and **G**. WB analysis of SLC25A39 in hiPSC-ECs ± ASNase (100 mU/mL) and ± erastin for 48 hrs, respectively. **H**. Microscopy images of WT and GCN2 KO hiPSC-ECs in response to shScr (control) and two different shRNA against SLC25A39 in presence of ASNase (100 mU/mL for 48 hrs).

Mitochondria require ample supplies of GSH to protect against oxidative stress. Since GSH is synthesized in the cytosol, a mechanism to import GSH into the mitochondria is required. Recent studies identified the mitochondrial membrane carrier SLC25A39 as a mitochondrial GSH transporter^26^. Protein degradation has been identified as the primary mechanism of regulation of SLC25A39 protein level^27,28^. Mitochondrial protease AFG3L2 maintains SLC25A39 at low levels under physiological conditions. Chemical-mediated depletion of GSH using buthionine sulfoximine (BSO) and erastin (inhibitor of SLC7A11) dissociate AFG3L2 from SLC25A39 and increase the SLC25A39 protein level. We recently uncovered another regulatory mechanism of SLC25A39 via translational control^29^. SLC25A39 mRNA harbors a highly conserved uORF at its 5’UTR, a characteristic of p-eIF2α sensitive mRNAs such as ATF4 and Elongin BC And Polycomb Repressive Complex 2 Associated Protein (EPOP)^29^. Additionally, our ribosome footprinting analysis revealed that p-eIF2α promotes the translation of SLC25A39 mRNA (Figure 5E)^29^. We hypothesized that SLC25A39 serves a critical function in maintaining EC mitochondrial oxidative homeostasis and prevents EndMT during amino acid deprivation. Western blot analysis confirmed higher expression of SLC25A39 protein in WT hiPSC-ECs treated with erastin or ASNase, an increase that was not observed in their GCN2 KO counterparts (Figure 5F and G). These data demonstrate that SLC25A39 is a translational target of the. GCN2-eIF2α pathway. Consistently, in response to ASNase treatment, SLC25A39-knockdown WT hiPSC-ECs undergo the same spindle-shaped morphology transition observed in ASNase-treated GCN2 KO hiPSC-ECs (Figures 5H and S6D).

Collectively, our results demonstrate that multiple downstream targets of the GCN2-eIF2α pathway contribute to preserving EC identity and preventing EndMT during amino acid restriction. These targets include SLC7A11 which is transcriptionally controlled by ATF4, and SLC25A39 which is translationally controlled by p-eIF2α (Figure 6).

**Figure 6.**
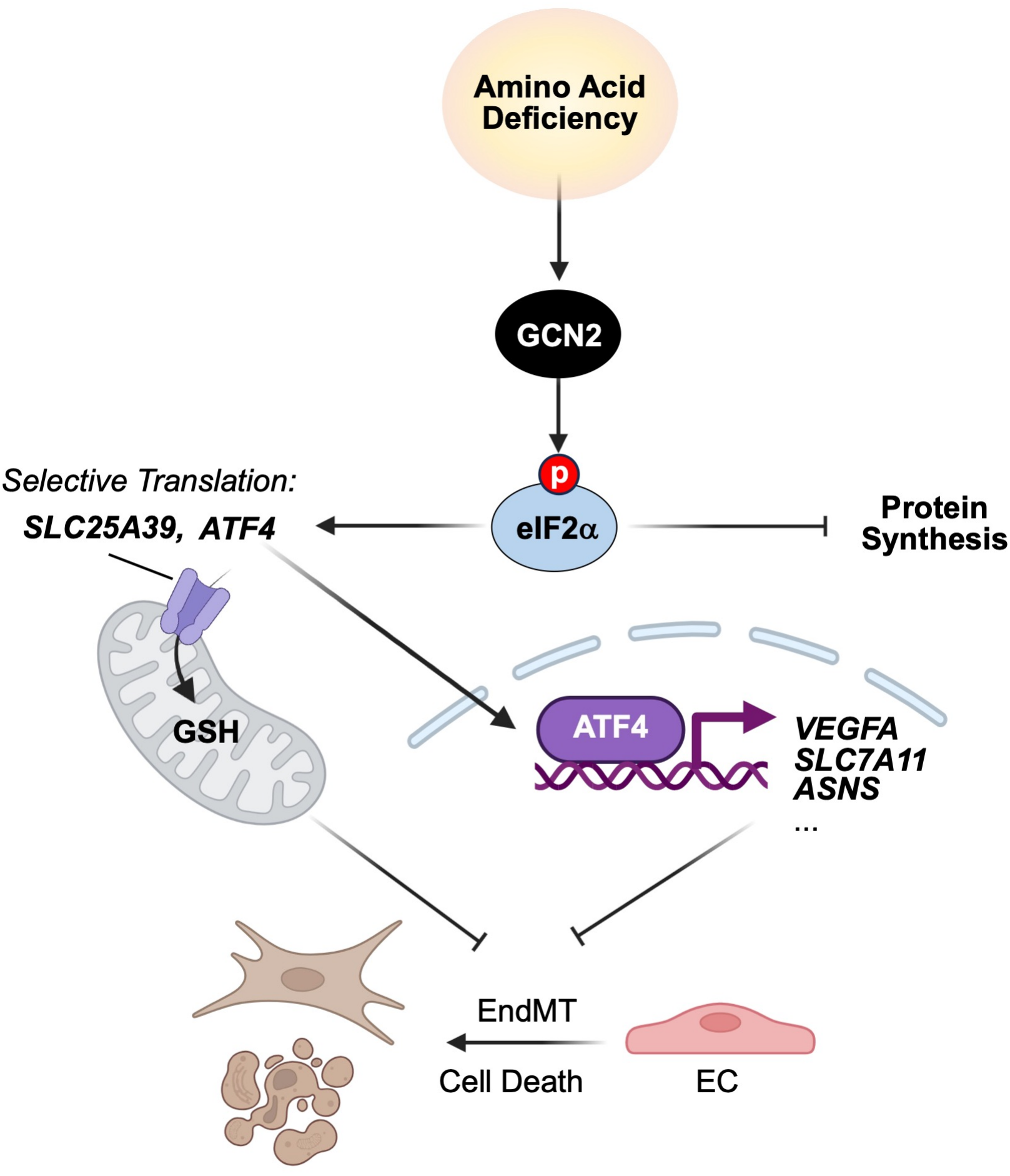
The GCN2-eIF2α pathway inhibits EndMT and improves EC survival in response to amino acid deprivation. The model summarizing a GCN2-dependent regulation of EndMT via translational control of ATF4 and SLC25A39. Created with BioRender.com

## Discussion

In this study we assess the role of GCN2 in maintaining EC identity and inhibiting EndMT using WT and GCN2 KO hiPSC-derived ECs. Our results demonstrate that GCN2 suppresses EndMT under asparagine and glutamine deficiency via transcriptional upregulation of an ATF4 target involved in cystine import (SLC7A11), and translational control of SLC25A39, the principle mitochondrial glutathione transporter. Our results suggest that lack of GCN2 promotes EndMT during amino acid deprivation at least partially independent of TGFβ signaling. In addition, our data demonstrate that ASNase treatment induced mitochondrial spatial reorganization and morphological remodeling and suppresses oxidative phosphorylation in GCN2 KO hiPSC ECs.

We observed the suppression of mitochondrial GSH importer, SLC25A39, induces an EndMT phenotype in ASNase-treated WT hiPSC-ECs. While SLC25A39-mediated GSH import has been linked to mitochondrial dysfunction, its role in regulating cellular redox is less clear^26–28,30^.

Restriction of sulfur amino acids (methionine and cysteine) promotes angiogenesis via activation of the GCN2/ATF4 pathway. ATF4-dependent expression of vascular endothelial growth factor A (VEGFA) and cystathionine-γ-lyase (CTH; CSE) increases the production of hydrogen sulfide (H2S), a proangiogenic gas. H2S induces pro-angiogenic effect by inhibiting mitochondrial electron transport and oxidative phosphorylation^3^. In our study, while ASNase-mediated depletion of asparagine and glutamine upregulates VEGFA levels (Fig. 3C, D), this does not translate to functional proangiogenic activity in migration assays (Fig. 1H and I). Together, these data demonstrate the distinct, amino acid-dependent regulation of endothelial cells and underscore the essential roles of asparagine and glutamine in maintaining endothelial health.

Whole-genome sequencing identified that autosomal recessive mutations in EIF2AK4 (which encodes the GCN2 kinase) cause pulmonary veno-occlusive disease (PVOD) and pulmonary capillary hemangiomatosis (PCH). However, the underlying mechanisms remain incompletely understood. Our study provides compelling evidence of the critical role of endothelial-to-mesenchymal transition (EndMT) in mediating this lung vasculature defect under nutrient stress.

Consistently, co-treatment of isolated human lung ECs with GCN2iB and bleomycin promotes expression of TWIST1 (an EndMT marker)^31^. Both activation and inhibition of ISR pathway have been linked to pathological change in the lung vessels and pulmonary hypertension^32–34^. While GCN2-null mice are protected against hypoxia induced pulmonary hypertension^32^ GCN2^−/-^ mice display a mild pulmonary hypertension phenotype at steady state which is aggravated in response to chronic administration of LPS^34^. These data highlight cell type and context-dependent roles of GCN2 in vascular biology.

Mitochondrial respiration is necessary for both EC proliferation and angiogenesis. Specifically, inhibition of respiratory chain complex III impairs proliferation and decreases amino acid levels in ECs. In lung ECs, complex III inhibition also upregulates key metabolic targets of the GCN2-ATF4 pathway, including Mthfd2, Phgdh, Shmt2, Ass1, Asns, Got1^35,36^. Together with our findings, these results demonstrate that GCN2 and mitochondrial function are tightly coupled and are required to maintain amino acid homeostasis to support EC proliferation.

## Acknowledgments

This work was funded by NIH R01 HL163806 awarded to S.T. and supported by NIH-NHLBI F31HL170726 awarded to P.T. S.-G.O. was supported by NIH R01 HL148756, R01 HL173315 and Department of Defense (DOD) HT9425-23-1-0104. We would like to thank the UIC Research Informatics Core, supported in part by NCATS through Grant UM1TR005438 for providing bioinformatics analysis. We also thank the Metabolomics Core Facility (MCF) at Robert H. Lurie Comprehensive Cancer Center (generously supported by NCI CCSG P30 CA060553) of Northwestern University and the members of the Ben-Sahara Lab (Northwestern University) for metabolomics data acquisition and analysis.

## Author contributions

P.T.: conceptualization, formal analysis, investigation, methodology, project administration, visualization, M.A. and N.S.: ribosome footprinting analysis and visualization. J.R.D.: provided assistant for MitoSox analysis, writing-review & editing. S.B.N.: investigation, methodology. N.T.: formal analysis, investigation. A.R.: western blotting. P.K.L.M. analysis and visualization of scRNA-seq data. B.Z.: conceptualization, formal analysis, resources, validation, supervision for mitochondrial stress test. I.B.S.: supervision and analysis of metabolomic data. K.W.K: conceptualization, methodology, resources, supervision. S.G. O.: conceptualization, formal analysis, funding acquisition, investigation, methodology, resources, supervision, validation, S.T.: conceptualization, formal analysis, funding acquisition, investigation, methodology, project administration, resources, supervision, validation, visualization. All the authors contributed to writing-original draft preparation, writing-review & editing.

## Materials and Methods

### Generation of GCN2 KO (Knockout) human iPSCs

Two GCN2 KO hiPSC cell lines were generated by Nova Medical School by co-transfecting (using the Amaxa nucleofection program B-016) the cells with the Cas9-guide ribonuclear complex and GFP plasmid (to identify the co-transfected cells during sorting). Guide RNA targets exon 9 of eIF2AK4 (g37: 5’ AGGATGACCGAGCTGCACGCGGG 3’). The parental isogenic control line (WT) was transfected with Cas9 and GFP plasmid, but no guide RNA. The T7EI assay, sequencing, and western blotting were used to verify GCN2 KO clones.

### Human iPSC culture and differentiation

Human iPSCs were maintained on hESC-qualified Matrigel (Corning)-coated 6-well plates containing Essential E8 (E8) Medium (Gibco) and Antibiotic-Antimycotic (Anti-Anti) 100X (Gibco) and incubated at 37 C, 5% CO_2_. Cells were routinely passaged at a ratio of 1:10 using 0.5 mM EDTA (Gibco) in DPBS and replated onto hESC-qualified Matrigel coated 6-well plates containing E8 medium, Anti-Anti and 10 µM Y-27632 ROCK inhibitor (Selleckchem). After 24 hours, the medium was replaced with E8 + Anti-Anti without Y-27632.

### Human iPSCs differentiation to ECs

For the differentiation of hiPSCs to hiPSC-ECs, cells were differentiated following the protocol published by Patsch et al., 2015.^60^ Specifically, hiPSCs were plated on hESC-qualified Matrigel coated 6-well plates at a density of 35-45 × 10^4^ cells per well in E8 medium containing 10 µM Y-27632 ROCK inhibitor. The following day (Day 1), the medium was replaced with 0.22 mm sterile filtered N2B27 medium (1:1 mixture of DMEM:F12 with GlutaMAX and Neurobasal Medium, N-2 supplement 100X, B-27 supplement minus insulin 50X, Anti-Anti and 1% beta-mercaptoethanol) with 6 µM CHIR99021 (Sigma) and 25 ng ml^−1^ Human BMP-4 Recombinant Protein (PeproTech). On Day 4, the medium was replaced with Stem Pro-34 SFM medium (Gibco) containing Anti-Anti, GlutaMAX, Human VEGF-165 Recombinant Protein 200 ng ml^−1^ (Peprotech) and 2 µM forskolin (Sigma). After one day, the medium is renewed. On Day 6, the cells were dissociated with TrypLE Express (Gibco) and separated using a MidiMACS separator, LS Columns, and CD144 Microbeads (Miltenyi Biotech). Following separation, the CD144+ cells (hiPSC-ECs) were replated on human fibronectin-coated 6-well plates in EC expansion medium (StemPro-34 SFM, Glutamax, Anti-Anti, 50 ng ml^−1^ human VEGF-165) at a density of 25-30 × 10^4^ cells per well. After 2 days, EC expansion medium was replaced with Endothelial Growth Medium-2 (EGM2) (Lonza). Cells at confluency were cryopreserved prior to experimental use. Unless indicated, hiPSC-ECs were maintained on human fibronectin coated 6-well tissue culture plates in EGM2 medium and incubated at 37 °C, 5% CO_2_. Medium was changed every other day, and cells were passaged when they reached 80% confluency. Cells on passage 2-4 were used for experiments.

### HEK293T

Cells were maintained in 15 cm^2^ culture dishes containing Dulbecco’s modified Eagle’s medium (DMEM) (Gibco), 10% Fetal bovine serum (FBS) (Sigma), Penicillin Streptomycin Solution 100X (Corning). For ASNase treatment experiments, cells were seeded into 6 well plates prior to treatment.

### Chemicals and reagents

L-asparaginase derived from *Escherichia coli* 1 mg or 100-300 units of lyophilized powder (Sigma-Aldrich #A3809) was dissolved in 1 mL of sterile ddH2O and used for *in vitro* experiments. Cytokine induction of EndMT was accomplished by incubating hiPSC-ECs with 10 ng mL^−1^ TGFβ1 (Peprotech) and 1 ng mL^−1^ IL1β (Peprotech) for 5 days. GCN2iB 1 µM (MedChemExpress #HY-112654). Erastin 5 µM (MedChemExpress). Commercially available short-hairpin RNA (shRNA) used were shRNA human ATF4 (Sigma # TRCN0000013573), shRNA human GCN2 (Sigma #TRCN0000300850), and non-targeting shRNA (Sigma # SHC002).

### Cell viability

Human iPSC-ECs were seeded into human fibronectin coated 12 well tissue culture plates at a density of 1 × 10^5^ cells per well. EGM2 ± 1000 mU/mL ASNase was added. After 24 hrs or 48 hrs, cells were dissociated using TrypLE Express and Trypan blue (Sigma) was used to determine the number of viable cells per well. To compare cell viability at 48 hrs, an additional 1000 mU/mL ASNase was added to cells treated with ASNase after 24 hrs.

### Cell Migration

Confluent hiPSC-ECs in 48 well fibronectin coated plates were scraped with a p200 pipet tip to create a straight line or “scratch” in the cell monolayer. Cells were washed once with PBS and fresh EGM2 ± 100 mU/mL ASNase was added. Brightfield images of the scratch were then captured (0 hr), and after 18 hr incubation. The distance of from one side of the scratch to the other was compared between 0 hr and 18 hr using the Image J/Fiji plugin “Wound Healing Size Tool” ^61^ to quantify the percentage of wound closure.

### Immunofluorescence microscopy

Human iPSC-ECs were placed onto Matrigel-coated round coverslips within a 12 well plate. After treatment or incubation, the cells were washed twice with PBS then fixed with 2% paraformaldehyde (PFA) at room temperature for 20 minutes. PFA was removed and cells were washed with PBS three times. Cells were permeabilized with 0.2% Triton X-100 solution in PBS for 20 minutes and then rinsed three times with 100 mM glycine in PBS. The cells were then incubated in blocking solution consisting of 2% bovine serum albumin (BSA) in IF buffer (PBS, 0.2% Triton X-100, 0.05% Tween 20) for 30 minutes. After blocking, the cells were incubated overnight at 4 °C with primary antibodies diluted in blocking solution. The next day, cells were washed three times with IF buffer and incubated with fluorophore-conjugated secondary antibodies diluted in blocking buffer for 45 minutes while protected from light. Lastly, the cells were washed three times in IF buffer and the coverslips were mounted onto glass slides using Prolong Gold Antifade Reagent with DAPI (Cell Signaling). Coverslips were sealed to the slide using clear nail polish. Slides were imaged using a Zeiss LSM880 Confocal Microscope.

### Western Blot Analysis

Cells were collected into microcentrifuge tubes with ice cold RIPA Buffer (Sigma) containing Protease Inhibitor (Sigma) and Phosphatase inhibitor (Roche). After 30 min rotation in the cold room and cell lysate were centrifuged at 12,000 x g for 10 minutes. Lysates were removed and placed into new microcentrifuge tubes. Protein concentration was measured using a Pierce BCA protein assay kit (Thermo Scientific). Lysates were mixed with 6X Laemmli SDS buffer (Thermo Scientific) and heated at 95 ° C for 5 minutes. Protein lysates were separated using 10% SDS-PAGE handcast gels and then transferred to a 0.2 mM nitrocellulose membrane utilizing a Mini-PROTEAN Tetra cell system (Bio-Rad). After blocking the membrane with blocking solution (5% dry milk powder in TBST (Tris-buffered saline with 0.1% Tween 20)) for 1 hour, the membrane was rinsed in TBST and incubated in the primary antibody overnight at 4 °C. The next day, the primary antibody was removed, and the membrane was washed with TBST three times, 10 minutes per wash. The membrane was then incubated in secondary antibody diluted in 5% blocking buffer for 45 minutes and then washed with TBST three times, 10 minutes per wash. Proteins were detected using Clarity Western ECL Substrate (Bio-Rad) and developed on HyBlot CL autoradiography film (Thomas Scientific) or imaged on the iBright FL1500 imager (Invitrogen).

### Flow cytometry

WT and GCN2 KO hiPSC-ECs were treated with ASNase (100 mU/mL) for 48 hrs and labelled with MitoSOX green from Invitrogen. Cells were evaluated by an LSR Fortessa flow cytometer (BD Biosciences). Analysis was performed using Flowjo software (version 10.8).

### RNA extraction and RT-qPCR

RNA was isolated using TRIzol reagent (Invitrogen) according to manufacturer’s instructions. Complementary DNA was synthesized with Oligo(dT) 12-18 primer, dNTP Mix, 5X First Strand Buffer, 0.1 M DTT, MgCl_2_, SuperScript III Reverse Transcriptase (Invitrogen) and RiboLock RNase Inhibitor (Thermo Scientific). Real-time qPCR was performed using SSO Advanced Universal SYBR Green Supermix (Bio-Rad) and the QuantStudio 6 Pro system (Applied Biosystems). Relative mRNA expression of three technical replicates was normalized to *Gapdh* or *β-Actin* unless indicated otherwise. Primers used are summarized in Table 2.

**Table 1.** Antibodies.

| **Antibody** | **Manufacturer** | **Catalog #** | **Application/ concentration** |
|---|---|---|---|
| Actin | Abcam | AB179467 | WB 1:10,000 |
| Alexa Fluor 488 anti-mouse IgG (H+L) | Invitrogen | A11001 | IF 1:500 |
| Alexa Fluor 594 anti-goat IgG (H+L) | Invitrogen | A11058 | IF 1:500 |
| Alexa Fluor 594 anti-rabbit IgG (H+L) | Invitrogen | A11012 | IF 1:500 |
| Alpha-SMA | Cell Signaling Technology | 48938T | IF 1:500<br>WB 1:1000 |
| Alpha-tubulin | Cell Signaling Technology | 2144S | WB 1:1000 |
| Anti-goat IgG (H+L) Peroxidase conjugated | Jackson ImmunoResearch | 805-035-180 | WB 1:10,000 |
| Anti-mouse IgG HRP conjugate | Promega | W402B | WB 1:10,000 |
| Anti-rabbit IgG HRP conjugate | Promega | W401B | WB 1:10,000 |
| CD144 | R&D Biosystems | AF938 | IF 1:500<br>WB 1:1000 |
| CD144 MicroBeads | Miltenyi Biotec | 130-097-857 | MACS |
| eIF2α | Santa Cruz | sc-133227 | WB 1:500 |
| GCN2 | Cell Signaling Technology | 3302S | WB 1:1000 |
| PAI1 | Abcam | ab317604 | IF 1:500 |
| p-eIF2α | Abcam | AB32157 | WB 1:1000 |
| SLC25A39 | Cell Signaling Technology | 33871 | WB 1:500 |
| VWF | Millipore-Sigma | AB7356 | IF 1:200 |

**Table 2.**
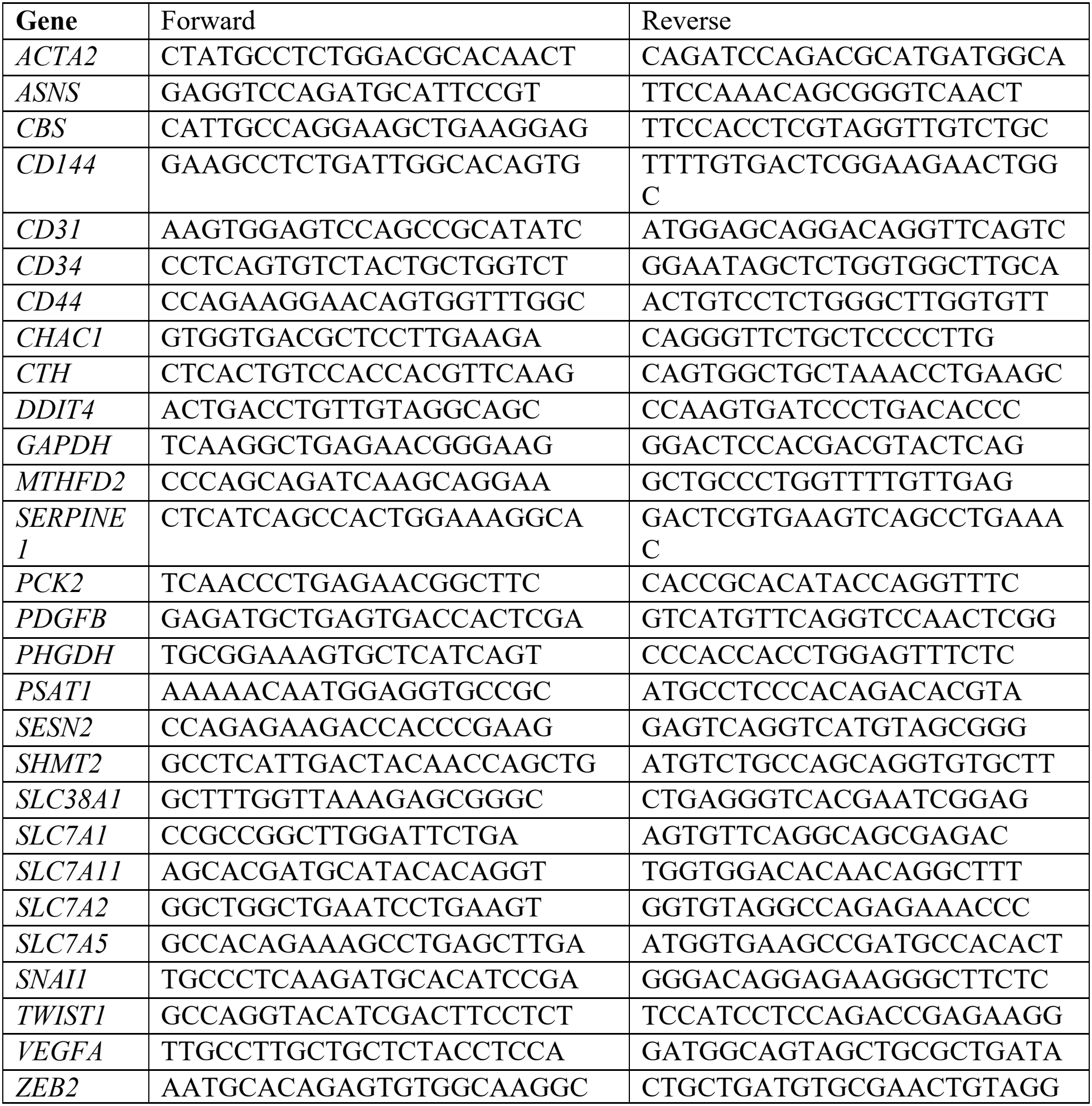
Primers.

**Table 3.**
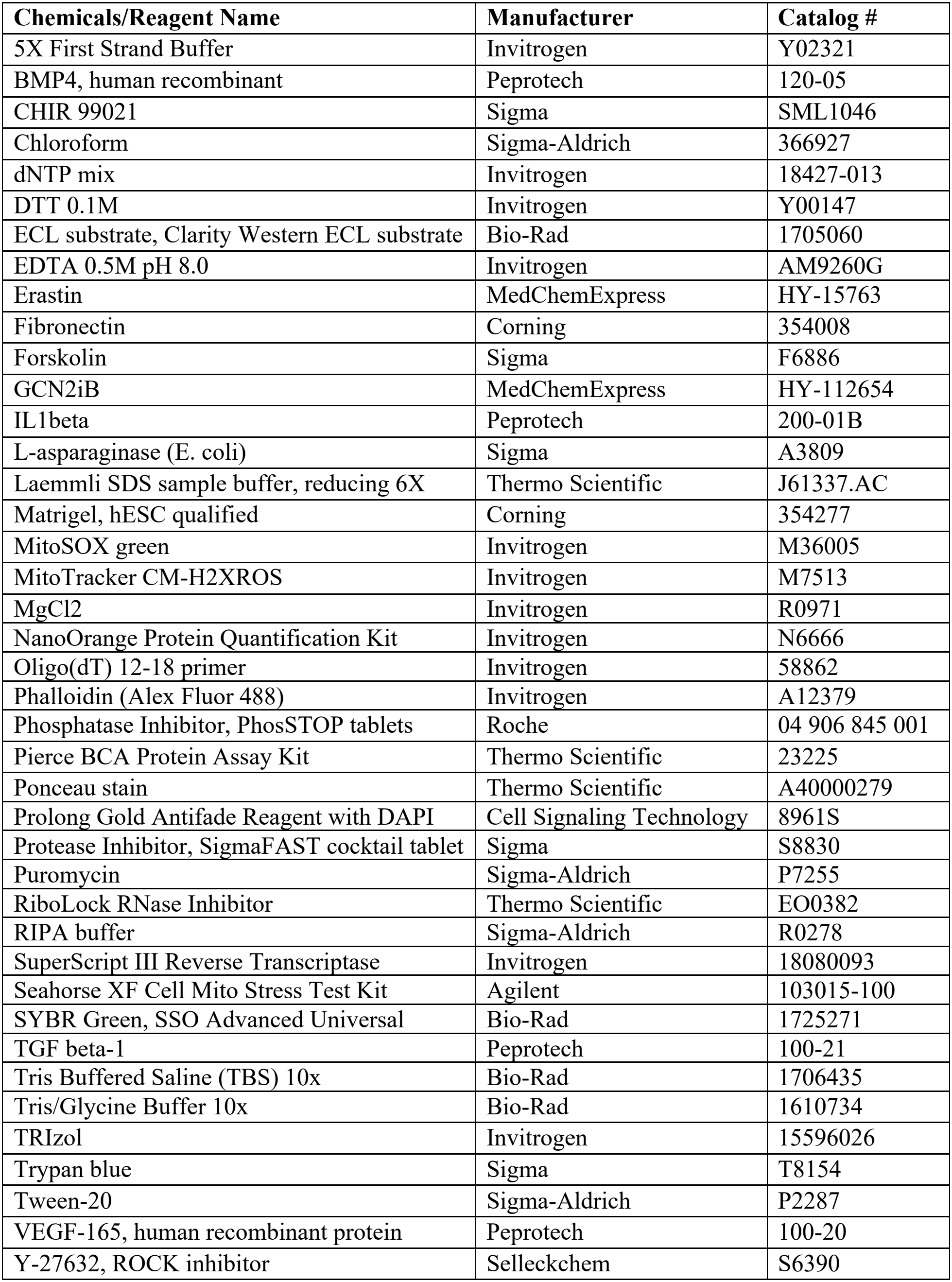
Chemicals and Reagents.

| **Chemicals/Reagent Name** | **Manufacturer** | **Catalog #** |
|---|---|---|
| 5X First Strand Buffer | Invitrogen | Y02321 |
| BMP4, human recombinant | Peprotech | 120-05 |
| CHIR 99021 | Sigma | SML1046 |
| Chloroform | Sigma-Aldrich | 366927 |
| dNTP mix | Invitrogen | 18427-013 |
| DTT 0.1M | Invitrogen | Y00147 |
| ECL substrate, Clarity Western ECL substrate | Bio-Rad | 1705060 |
| EDTA 0.5M pH 8.0 | Invitrogen | AM9260G |
| Erastin | MedChemExpress | HY-15763 |
| Fibronectin | Corning | 354008 |
| Forskolin | Sigma | F6886 |
| GCN2iB | MedChemExpress | HY-112654 |
| IL1beta | Peprotech | 200-01B |
| L-asparaginase (E. coli) | Sigma | A3809 |
| Laemmli SDS sample buffer, reducing 6X | Thermo Scientific | J61337.AC |
| Matrigel, hESC qualified | Corning | 354277 |
| MitoSOX green | Invitrogen | M36005 |
| MitoTracker CM-H2XROS | Invitrogen | M7513 |
| MgCl2 | Invitrogen | R0971 |
| NanoOrange Protein Quantification Kit | Invitrogen | N6666 |
| Oligo(dT) 12-18 primer | Invitrogen | 58862 |
| Phalloidin (Alex Fluor 488) | Invitrogen | A12379 |
| Phosphatase Inhibitor, PhosSTOP tablets | Roche | 04 906 845 001 |
| Pierce BCA Protein Assay Kit | Thermo Scientific | 23225 |
| Ponceau stain | Thermo Scientific | A40000279 |
| Prolong Gold Antifade Reagent with DAPI | Cell Signaling Technology | 8961S |
| Protease Inhibitor, SigmaFAST cocktail tablet | Sigma | S8830 |
| Puromycin | Sigma-Aldrich | P7255 |
| RiboLock RNase Inhibitor | Thermo Scientific | EO0382 |
| RIPA buffer | Sigma-Aldrich | R0278 |
| SuperScript III Reverse Transcriptase | Invitrogen | 18080093 |
| Seahorse XF Cell Mito Stress Test Kit | Agilent | 103015-100 |
| SYBR Green, SSO Advanced Universal | Bio-Rad | 1725271 |
| TGF beta-1 | Peprotech | 100-21 |
| Tris Buffered Saline (TBS) 10x | Bio-Rad | 1706435 |
| Tris/Glycine Buffer 10x | Bio-Rad | 1610734 |
| TRIzol | Invitrogen | 15596026 |
| Trypan blue | Sigma | T8154 |
| Tween-20 | Sigma-Aldrich | P2287 |
| VEGF-165, human recombinant protein | Peprotech | 100-20 |
| Y-27632, ROCK inhibitor | Selleckchem | S6390 |

**Table 4.**
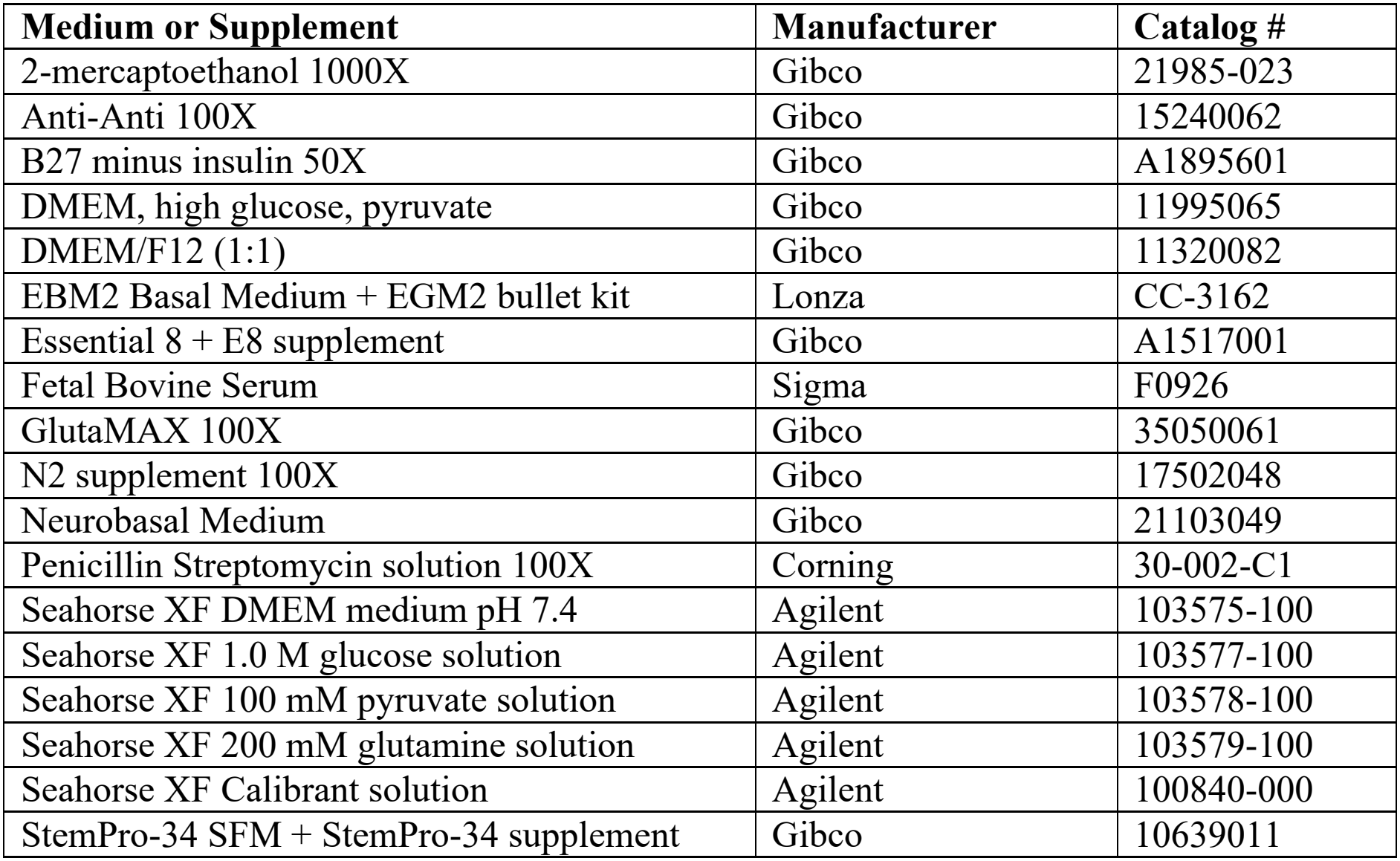
Cell culture media and supplements.

### RNA sequencing (RNA-seq)

WT, GCN2 KO 10 and GCN2 KO 16 hiPSC-ECs were treated with ASNase (0, 100, or 1000 mU/mL) for 4 hours. After RNA extraction and purification (using TRIzol), samples were sent to Novogene (Sacramento, CA) for mRNA library prep, sequencing, and analysis.

### Transfection

Transient transfection was performed using Lipofectamine 2000 reagent (Invitrogen) according to the manufacturer’s instructions.

### Metabolite profiling and analysis

Metabolites were extracted on dry ice with 80% methanol (−80 °C), as described previously.^63^ Metabolite extract from three biological replicates was dried down under nitrogen gas and further processed by the Ben-Sahra laboratory (Northwestern University, Chicago). Metabolomics experiments were performed by the Metabolomics Core Facility (MCF) at Robert H. Lurie Comprehensive Cancer Center (generously supported by NCI CCSG P30 CA060553) of Northwestern University. Comprehensive Hydrophilic Metabolites Panel (CHMP) – Profiling data were analyzed by the Ben-Sahra Laboratory. Total Ion Count (TIC) was used for normalization. Normalized peak area was calculated by dividing reported peak area by each sample specific normalization factor (TIC divided by lowest TIC value of sample set). The UIC Research Informatics Core provided additional analysis and heatmap generation.

### Mitochondrial Function Assessment

Human iPSC-ECs were plated onto fibronectin-coated XF96 plates at ∼ 2 × 10^4^ cells per well in EGM2 medium. The following day, the medium was changed to fresh EGM2 medium with or without ASNase 100 mU/mL. After 24 hrs, medium was removed and cells were washed with Seahorse XF Assay medium (DMEM containing 1mM pyruvate, 2 mM glutamine and 10 mM glucose). The Seahorse XFe96 Analyzer and Seahorse XF Cell Mito Stress Test Kit (Agilent) were used to assess mitochondrial function per manufacturer’s instructions. Final well concentrations for test compounds were Oligomycin 1.5 μM, 0.5 μM FCCP and Rot/AA 0.5 μM. Assay data were downloaded and analyzed using Wave software and the Agilent Seahorse Analytics online platform. Following the assay, cells were lysed and total protein in each well was quantified using the NanoOrange protein quantification kit (Invitrogen). All assay data were normalized to total protein concentration.

### Statistical Analysis

Statistical tests were performed with GraphPad Prism software. For comparison between two groups, 2-tailed, unpaired Student’s t-tests were used. For comparison between more than 2 groups, ANOVA with Tukey’s or Šidák’s multiple comparisons test were used. Adjusted P values less than 0.05 were considered statistically significant. Novomagic, an online RNA-seq Bioinformatics Analysis was utilized for analyzing RNA-seq data and heatmaps. RNA seq gene ontology (GO) analysis and graphs were generated using ShinyGO http://bioinformatics.sdstate.edu/go.^67^ A portion of bioinformatics analysis in this project was performed by the UIC Research Informatics Core, supported in part by NCATS through Grant UM1TR005438.

### Gene selection

Protein encoding genes that were significantly increased (padj < 0.05) in response to 100 ASN or 1000 ASN in the WT (0 ASN) group were initially selected. Genes that were also significantly increased (padj < 0.05) in KO groups in response to 100 ASN or 1000 ASN were then excluded from the selected genes. This resulted in 76 protein encoding genes selected for further analysis. See `selected_genes.xlsx` for a listing of genes that were selected.

### Pathway enrichment analysis

Pathway enrichment statistics were computed using Fisher’s Exact Test [2] with the MSigDB Gene Ontology Biological Process (GO BP) pathway database [3,4] used as a reference.

Adjusted p values (q values) were calculated using Benjamini-Hochberg FDR correction [5] and significantly enrichched pathways were determined with an FDR threshold of 0.05. The `selected_genes.go.bp.xlsx` file contains the pathway enrichment analysis results.

Semantic similarity between enriched GO terms was calculated and plotted using the GOSemSim and rrvgo R libraries [6,7]. The semantic similarity stats can be found in the `selected_genes.rrvgo.xlsx` file. The multidimensional scaling plot and space-filling visualization (treemap) figures generated by rrvgo.

### The differential metabolomics abundance analysis

TIC normalized data was log2 transformed using a pseudocount of 1. Differential abundance analysis was done using limma in R.

## Data availability

RNA-seq datasets analyzed in this study are publicly available in the Gene Expression Omnibus (GEO) under accession numbers GSE355686.

---

**Supplemental Figure 1. Generation of EIF2AK4/GCN2 Knockout Human Induced Pluripotent Stem Cells. A.** Dot blot showing the relative expression of various components of integrated stress response pathway in human lung endothelial cells. Data adopted from^10^. **B**. Sequencing analysis of isogenic control and CRISPR-Cas9-generated GCN2 KO hiPSC clones. **C**. Immunofluorescence staining of isogenic control and GCN2 KO hiPSCs for pluripotency markers Octamer-binding transcription factor 4 (OCT4) and Stage-specific embryonic antigen 4 (SSEA4). **D**. Western blot analysis of isogenic control (WT) and GCN2 KO hiPSC cell lines (#10 and #16).

**Supplemental Figure 2. GCN2 phosphorylates eIF2α in response to ASNase. A.** Western blot of WT and GCN2 KO HEK293T cells treated with ASNase (0, 500, 1000, 1500 and 2000 mU/mL) for 6 hr. **B**. Western blot of WT and GCN2 KO hiPSC-ECs treated with 1000 mU/mL ASNase for 0, 0.5, 1, or 3 hrs. **C**. WT and GCN2 KO hiPSC-EC cell viability after treatment with 1000 mU/mL ASNase for 24 hrs. Cell viability % was calculated by counting the number of viable cells per well/total number of cells per well × 100. **D**. Microscopy images (10X) of control (untreated) and treated hiPSC-ECs (1000 mU/mL ASNase x 48 hr.). **E**. Quantification of immunostaining images related to Fig 2C and 2D. n=2-3, unpaired t-test, *: P<0.05; ****: P<0.0001.

**Supplemental Figure 3. Space-filling visualization (Treemap plot) of GO terms**. The GO terms related to GCN2-senstive targets from RNA-seq analysis WT and GCN2 KO hiPSC-ECs (Fig 3) were grouped (colored) based on their semantic similarity.

**Supplemental Figure 4. Metabolomics analysis of hiPSC-ECs**. **A**. Heatmap displaying 12 metabolites with a q-value of < 0.05 in WT and GCN2 KO hiPSC-ECs in response to ASNase measured by LC-MS/MS in 3 biological replicates per condition. Asparagine is included because it is the target for ASNase but it did not reach the genome-wide FDR threshold (q < 0.05) in the limma analysis. **B**. Peak area of cystine and SCC present in cell medium; normalized peak area of intracellular serine and taurine.

**Supplemental Figure 5. Lack of GCN2 increases the expression of multiple subunits of the electron transport chain complexes. A.** CellROX images of WT and GCN2 KO hiPSC-ECs ± ASNase 100 mU/mL for 48 hrs. **B.** MitoTracker images of WT and GCN2 KO hiPSC-ECs ± ASNase 100 mU/mL for 48 hrs. **C.** Bar graphs displaying basal respiration, ATP-linked respiration, proton leak, maximal respiration, spare respiratory capacity and non-mitochondrial respiration in WT and GCN2 KO hiPSC-ECs ± ASNase 100 mU/mL for 24 hrs. Data shown are mean ± SEM, n=4-8 samples. Data were normalized to total protein concentration. Significance determined by two-way ANOVA with Tukey’s multiple comparisons test, *: P<0.05; **: P<0.01; ***: P<0.001.

**Supplemental Figure 6. GCN2-eIF2α pathway regulates the translation of SLC25A39**. **A**-**B**. Gene ontology (GO) analysis for transcriptionally upregulated (**A**) and downregulated (**B**) mRNAs in GCN2 KO hiPSC-ECs compared with WT cells under ASNase treatment (100 mU/mL for 24 hrs). **C**. Heatmap displaying endothelial and EndMT associated DEGs in WT and GCN2 KO hiPSC-ECs ± ASNase 100 mU/mL for 24 hrs. **D.** RT-qPCR analysis of SLC25A39 gene expression in WT and GCN2 KO hiPSC-ECs in shScr (control) and two different shRNA against SLC25A39. Data shown are mean ± SD. n=3. Significance determined by two-way ANOVA with Tukey’s multiple comparisons test, ***: P<0.001.

